# Time course analysis of translational regulation in male meiotic anthers in *Zea mays*

**DOI:** 10.64898/2026.12.07.771966

**Authors:** Joke De Jaeger-Braet, Anastasiia O. Skuba, Martina Balboni, Robert Rauscher, Frauke Adamla, Zoya Ignatova, Maren Heese, Arp Schnittger

## Abstract

Precise temporal accumulation of proteins is crucial for the successful completion of complex processes such as sexual reproduction. Although protein abundance can be regulated at multiple levels, emerging evidence suggests that translational regulation is particularly important for meiosis across eukaryotes, from yeast to plants. However, how meiotic progression is precisely controlled and how translational regulation affects meiotic gene expression in plants is still poorly understood. Here, we compared the transcriptome and translatome of maize anthers at five distinct developmental stages covering meiosis and detected different patterns of regulation matching translational potentiation, buffering and temporal fine-tuning, as well as RNA-trend-independent translational profiles. The most profound changes in translatome were detected between pre-leptotene and leptotene, including a significant drop in translation of most ribosomal proteins. Furthermore, we present the synaptonemal complex component *ZYP1* as a prominent example of genes for which the transcript is detected at high levels already before prophase, while translation rises later, at the transition to leptotene. Additionally, we identified translated uORFs, including cases where uORF translation coincides with high main ORF translation, such as for *AGO18b*. Together, our data reveal dynamic translational reprogramming during meiosis in *Zea mays* and provide a resource for understanding how translation contributes to meiotic progression in plants.

**Significance Statement:** Knowledge on how protein amounts are regulated in plant meiosis, specifically during prophase I when recombination between homologous chromosomes happens, is scarce. Here we analyze the impact of translational control in anthers with a focus on meiotic genes, discovering diverse regulatory patterns including most prominent translational changes from pre-leptotene to leptotene as exemplified by the synaptonemal complex component *ZYP1*.

## Introduction

Reproductive development must be tightly coordinated in space and time to maximize fertility. Meiosis, a specialized nuclear division in which one round of DNA replication is followed by two rounds of chromosome segregation (meiosis I and II), reduces the chromosome number by half and thus enables sexual reproduction in eukaryotes. Meiosis also reshapes the genome by meiotic recombination and the formation of newly assorted chromosome sets. During meiotic recombination, homologous chromosomes (homologs) exchange DNA segments through crossovers involving, in most eukaryotes, homolog pairing and the formation of the synaptonemal complex (SC), which brings the homologs into close alignment.

Meiotic recombination and other meiosis-specific events depend on the coordinated availability of multiple proteins. For example, the correct formation of the SC during prophase of meiosis I requires the timed accumulation of its structural components, namely the lateral elements which derive from the chromosome axes of the two homologs, and the building blocks of the central region (Cahoon and Hawley, 2016; Page and Hawley, 2004; Yang *et al*., 2022). The lateral elements are connected by the transverse filament protein, such as ZYP1 in maize, and the central element, a collection of low-conserved proteins that localize to the middle of the central region of the SC (Golubovskaya *et al*., 2011; Vrielynck *et al*., 2023; Feng *et al*., 2025; Kursel *et al*., 2021; Seear *et al*., 2025). Notably, precocious accumulation of SC proteins results in meiotic failure in *Caenorhabditis elegans (Merritt and Seydoux, 2010)*.

The proteome of a cell is controlled at multiple levels, including mechanisms influencing the efficiency of translation and protein stability. Transcriptome analyses do not capture these layers of regulation and mRNA and protein abundance are frequently shown to correlate only poorly (Baerenfaller *et al*., 2012; Piques *et al*., 2009; H., Zhang *et al*., 2014; Hartmann *et al*., 2026). Plants, like other eukaryotes, employ a range of translational control mechanisms, including upstream open reading frames (uORFs), alternative translation initiation and miRNA-mediated regulation that contribute to the decoupling between transcript and protein levels (Li and Yu, 2021; Zhang *et al*., 2020; Fang and Liu, 2023). Interestingly, recent results from Arabidopsis indicate that a timely attenuation of translation is necessary for successful meiotic exit. The mechanism includes the sequestering of translation initiation factors into P-bodies at the end of meiosis II (Cairo *et al*., 2022; Cairo *et al*., 2026). However, these studies do not address the question of whether translational regulation is also relevant for the coordination of earlier phases of meiosis, especially prophase I, when recombination and synapsis take place.

Genome-wide analyses of plant meiosis are complicated by the fact that meiocytes are embedded in somatic tissues, restricting experimental accessibility. At the same time, this positioning reflects a tight interplay between meiocytes and the surrounding cell layers, in anthers in particular cells of the tapetum, which are in direct contact with the male meiocytes. Defective tapetum development has been shown to result in disrupted meiosis and reduced fertility and especially small RNA-based mechanisms are under investigation with respect to inter-tissue communication (Lei and Liu, 2019). For example, in Arabidopsis it has been found that tapetum-derived 24nt siRNAs move to male meiocytes and are important for the silencing of transposable elements in the male germline (Long *et al*., 2021). In addition, a recent study analyzing 24nt-Phasi RNAs in maize anthers reported that these anther-abundant small RNAs are predominantly produced in tapetum cells but are most highly enriched in meiocytes, suggesting movement among cell layers for this type of small RNA as well (Zhou *et al*., 2022).

Studies in Arabidopsis and maize have repeatedly reported that mRNAs of known meiotic regulators are detected not only in meiocytes but also in somatic cells surrounding meiocytes and/or in premeiotic cells, implying that other levels of regulation account for meiosis-specific protein accumulation and/or activity (Schmidt *et al*., 2011; Dukowic-Schulze, Sundararajan, *et al*., 2014; Nelms and Walbot, 2019; Han *et al*., 2022; Kelliher and Walbot, 2014). In addition, genome-wide analyses found transcripts for up to 50% of all genes to be present in meiocytes (Dukowic-Schulze, Harris, *et al*., 2014), and it has been discussed that this likely exceeds the number of gene products actually used in meiosis (Zhou and Pawlowski, 2014). It is difficult to support this assumption by proteomic studies due to low tissue availability. For example, proteomic analyses of premeiotic maize anthers in comparison to the transcriptome likely only detected a fraction of the whole anther proteome (H., Zhang *et al*., 2014; Hartmann *et al*., 2026).

A technique less sensitive to tissue scarcity and more closely reflecting a potential translational control than the comparison of transcriptome and proteome is ribosome profiling, as it directly measures which messenger RNAs are ribosome-associated at a specific developmental timepoint or experimental condition (Ingolia *et al*., 2009). In budding yeast, this approach has revealed a prevalent role of translational regulation in shaping the proteome of meiocytes. Moreover, it showed that meiosis-specific uORFs with non-canonical start-codons increase ribosome occupancy and translation efficiency of their downstream ORFs (Brar *et al*., 2012). Notably, in fission yeast the same regulatory logic does not apply (Duncan and Mata, 2014) indicating that translational control of meiosis does not follow a conserved scheme, but that it is shaped by species-specific mechanisms. A recent ribosome profiling experiment in maize has charted the translational dynamics across anther development as a whole, from early mitotic stages to mature pollen (Wang *et al*., 2026). However, the cytologically distinct subphases of prophase I, comprising the decisive moments of homologous pairing, synapsis and recombination, i.e., leptotene, zygotene, and pachytene have not been resolved.

Here, we combine precise cytological staging of maize anthers with matched ribosome profiling and RNA-seq across five consecutive developmental stages, with a focus on meiotic prophase I. We present a comprehensive overview of anther-expressed genes and provide a new resource that is easily accessible to select targets for an in-depth mechanistic analysis, as indicated for *ZYP1* and *AGO18b*. Our data show that translational regulation is extensive and diverse and especially prominent at the transition from pre-leptotene to leptotene.

## Results

### Ribosome profiling of maize anthers across meiotic prophase

To analyze to what extent translational control plays a role during meiosis in plants, we chose the agronomically important crop *Zea mays* (inbred line A188) as a model system. In maize, male meiosis takes around five days from leptotene to tetrad stage (Hsu *et al*., 1988). Florets along the main spike as well as the lateral branches of the male inflorescence display a developmental gradient, with the more advanced florets residing towards the tip of the main spike or branch, respectively. Within one floret, the three anthers are at the same developmental stage (Hsu and Peterson, 1981; Timofejeva *et al*., 2013). Acetocarmine staining of meiocytes was used to assign the meiotic stages along the developmental gradient. The extended meiotic duration and temporal-spatial correlation allowed us to clearly define and collect five distinct anther samples, namely anthers with meiocytes before leptotene (pre-leptotene, PRE), leptotene (LEP), zygotene (ZYG), pachytene (PACH) and post-diplotene (i.e. diakinesis till tetrad stage, postD) in two replicates **(Figure 1A)**. From each sample ribosome-protected fragments (RPF) and total RNA (hereafter called RNA) were isolated and deep sequenced, allowing the analysis of the transcriptome and translatome of anthers over the time course of meiosis. RNase A, which cleaves RNA 3′ of pyrimidine residues (C or U), was used for RPF preparation, as it resulted in the most complete digestion of polysomes into monosomes compared with RNase I or RNase T1 in our experimental setup.

**Figure 1.**
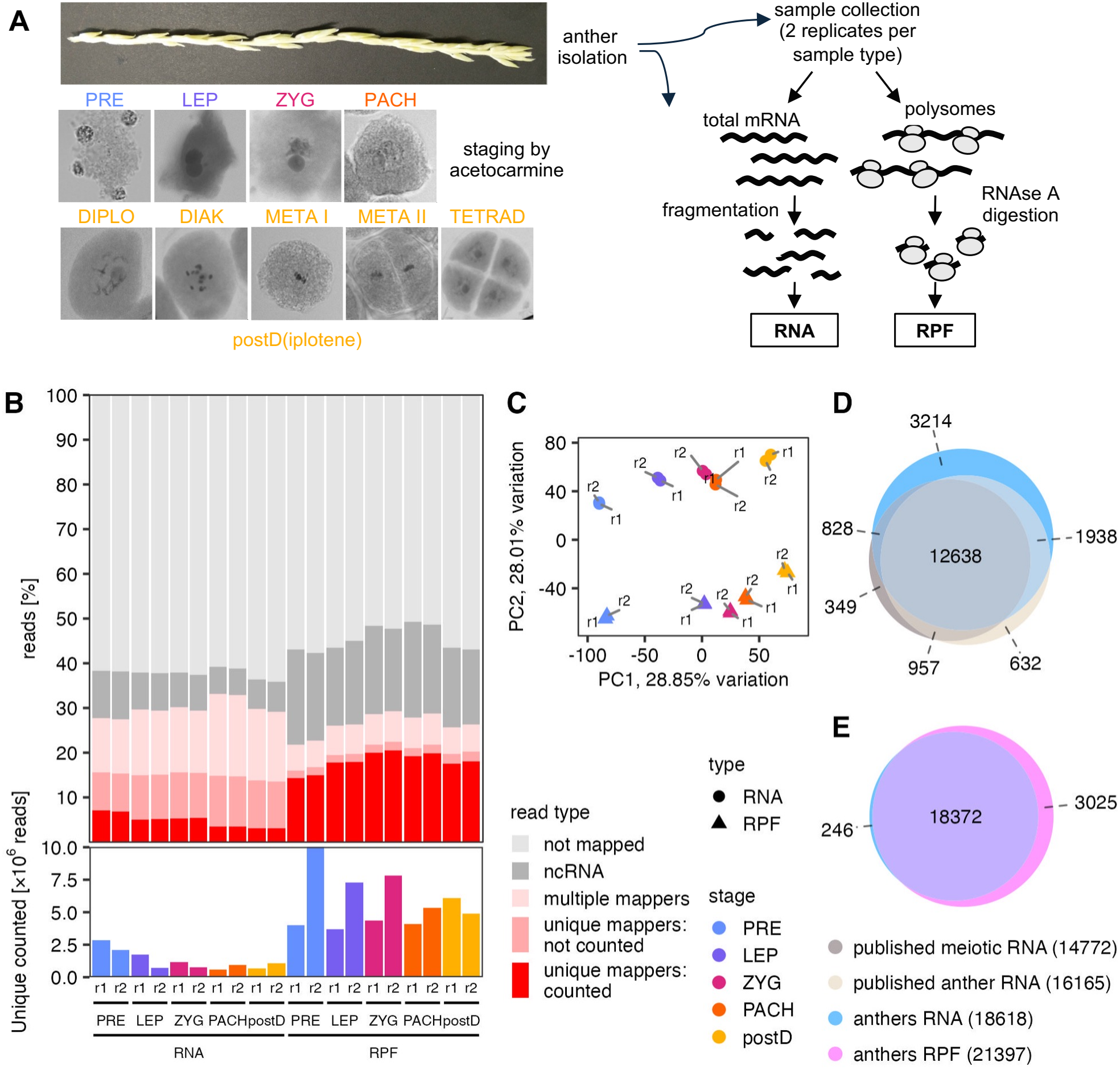
Library preparation and quality control of RNA and Ribo-seq data. **A** – Anther staging and library preparation. **B** – Percentage of reads *not mapped*, mapped to non-coding RNA (*ncRNA*), multiple loci (*multiple mappers*) and unique loci (u*nique mappers*) (Top panel) and the number of unambiguously exon-aligned unique mappers (*unique mappers: counted*) for every sample (Bottom panel). **C** – Principal component analysis of all 20 samples (five stages; two replicates (r1,r2)). **D** – Transcriptome comparison: comparison of genes with at least 5 TPM in at least 2 RNA samples (total of 18618 genes) with published meiocyte and anther transcriptomes (total of 14772 and 16165 genes, respectively, Dukowic-Schulze, Sundararajan, *et al*., 2014). **E** – RNA and RPF comparison: number of genes with at least five TPM in at least two samples (total of 18618 (RNA) and 21397 (RPF) genes, respectively).

### Maize meiotic anthers exhibit distinct transcriptome and translatome profiles

Between 14 and 67 million reads per sample were generated **(Figure 1B, Supplementary table 1)**, filtered for non-coding RNAs and mapped to the B73 genome (Zm-B73-REFERENCE-NAM-5.0.60) using the STAR aligner (Hufford *et al*., 2021; Yates *et al*., 2020) **(Supplementary figure 1)**. Quantification of reads mapping to different genomic features was performed by RiboMiner (Li *et al*., 2020) **(Supplementary figure 2A)**. RNA and RPF samples show a clear difference in the percentage of origin of the mapped reads. While RPF samples contain a higher percentage of known non-coding RNAs, mainly due to structural ribosomal RNAs from the isolated ribosomes, RNA samples contain a higher percentage of reads that map to introns and intergenic regions, possibly reflecting unspliced RNA, unannotated non-coding genes, transposable elements and/or DNA contamination **(Figure 1B, Supplementary figure 2A)**. The read length profiles of all samples are similar, with a median read length between 25-27 nt for RNA samples and 29-31 nt, for RPF samples **(Supplementary figure 2B)**. Comparing the metagene profiles for RNA and RPF data revealed that a larger fraction of reads maps to the 3’UTR in RNA compared to RPF samples, reflecting the fact that ribosomes are released from the RNA at the stop-codon **(Supplementary figure 2C)**. Residual RPF reads in the 3’UTR might be due to leaky stop-codons, post-termination ribosomes still bound to mRNA and/or misannotated genes.

About 0.6 to 10 million reads mapped uniquely and unambiguously to exons **(Figure 1B, Supplementary table 1)** and were used to generate a count matrix with HTSeq (Putri *et al*., 2022). The pairwise coefficient of determination *r²* between replicates, calculated on per-gene read counts, ranged from 0.990 to 0.999, indicating high reproducibility between replicates **(Supplementary figure 3A-B)**. A principal component analysis (PCA) comparing all 20 samples was carried out after normalization by variance stabilizing transformation (VST) and confirmed the high similarity between replicates, as they closely cluster. About 57% of the variation seen in the expression data can be explained by two principal components likely reflecting developmental stage (PC1, 28.85% of variation) and library type (PC2, 28.02% of variation) of the samples **(Figure 1C)**. A third principal component (PC3), explaining almost 11% of the variation, indicates greater similarity between anthers in leptotene, zygotene and pachytene, i.e., the major part of prophase I, compared to anthers before leptotene and post diplotene, on both RNA and RPF level **(Supplementary figure 3C).** To investigate which genes have the biggest impact on the PCs that correlate with developmental progression, we analyzed the genes in the top/bottom 5% range of PC1 and PC3 loadings **(Supplementary figure 3D)**, i.e., 21 genes in total. We found six lipid transfer protein genes (LPT) and two genes coding for enzymes involved in sporopollenin synthesis (CHLS1, 4CLL9), which likely reflects preparation for pollen exine synthesis (Huang *et al*., 2013; Liu and Fan, 2013). Also, interestingly, proteins with a possible regulatory function, i.e., an ubiquitin-like domain-containing protein and two ARGONAUTE (AGO) proteins (AGO1d and AGO5c) are among the proteins with top loadings.

Read counts were converted to transcripts per million (TPM), which normalizes read counts for both gene length and sequencing depth. The number of genes with at least five TPM per sample in at least two RNA samples is 18618, i.e., 47% of the total number of protein coding genes in maize and this gene list overlaps to a large degree with published transcriptome data from anthers as well as meiocytes (Dukowic-Schulze, Sundararajan, *et al*., 2014), re-analyzed with our pipeline for better comparability **(Figure 1D)**. Conversely, 21397 genes (54% of protein coding genes) were detected in at least two RPF samples with at least five TPM. A comparison of RNA and RPF data reveals that 246 genes are found only in the RNA set, while 18372 genes are present in the RNA as well as in the RPF data, indicating that most of the genes transcribed in maize anthers are also translated. About 3000 genes are present in the RPF set only, likely reflecting weakly transcribed genes that do not meet the applied threshold in the RNA analysis **(Figure 1E)**.

In summary, these results confirm good quality of the data and show that anthers clearly differ in transcriptome and translatome at different meiotic stages.

### Extensive translational regulation during the meiotic time course

Translational efficiency (TE) is defined as the ratio of RPF to RNA ([RPF]/[RNA]) and a change in TE is indicative of translational regulation. To identify genes that significantly change in TE during the meiotic time course, we performed a DESeq2 analysis. Aiming for robust results, we only considered genes with at least ten raw reads in at least two RNA samples in all DESeq2 calculations, i.e. 17656 genes in total. Using this cutoff, 4046 genes displayed a significant change in TE at a threshold of p < 0.005 **(Supplementary data 1).** A GO-term enrichment analysis of this gene group showed an overrepresentation of terms related to protein, carbohydrate and fatty acid metabolism, protein and lipid transport, microtubule-based movement, DNA replication, nucleosome assembly, heterochromatin formation and regulation of transcription **(Figure 2A)**. Further, clustering of z-score-normalized TE values for these genes revealed diverse patterns of TE dynamics over the time course of meiosis, including opposing trends (high-to-low and low-to-high) as well as transient peaks at one or several stages **(Figure 2B)**.

**Figure 2.**
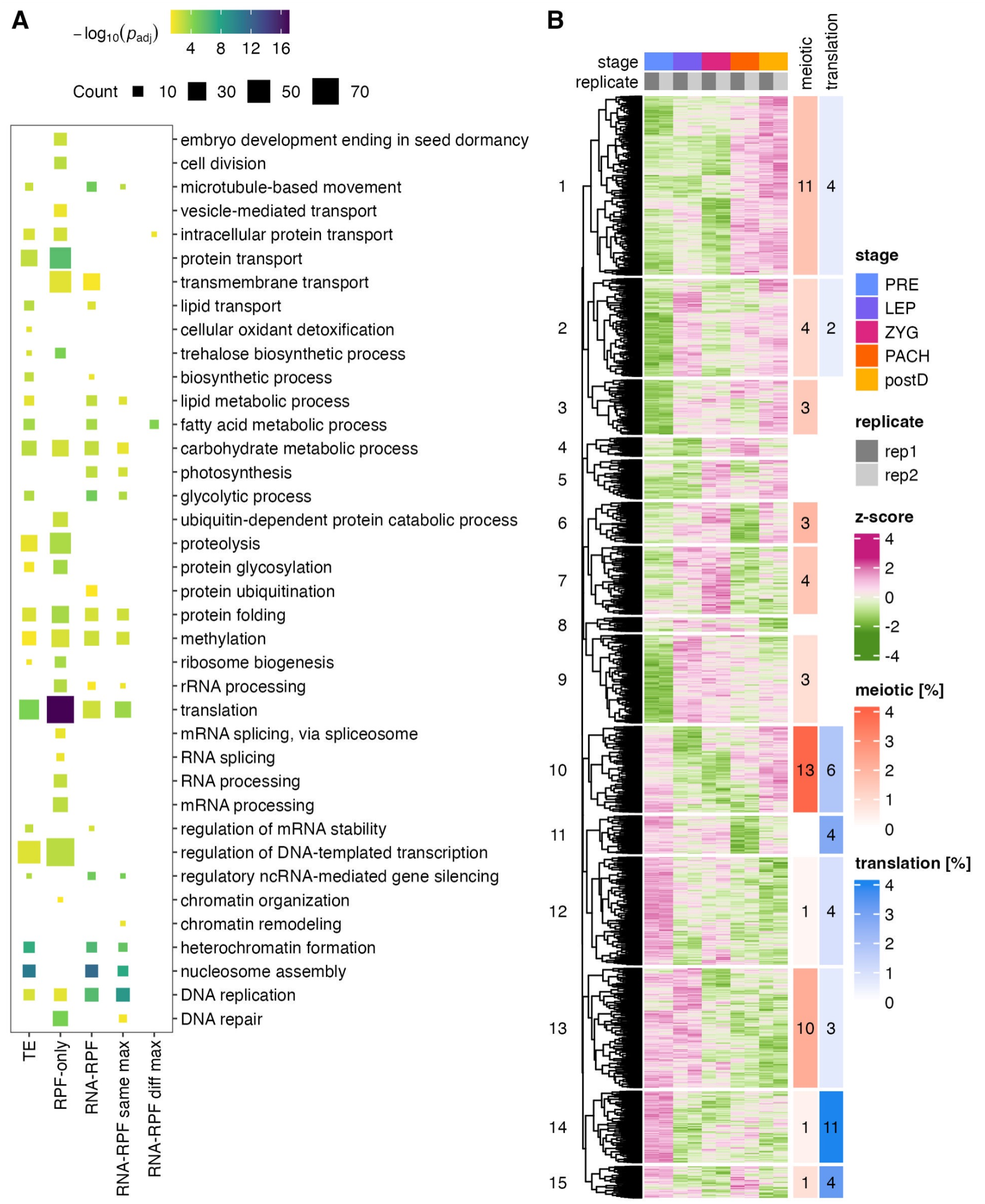
Dynamics of translation efficiency during the time course of meiosis. **A** – GO-term enrichment analysis (*biological process* gene ontology for Zea mays, obtained from biomaRt). **B** -Translation efficiency (TE) z-score normalised values for the genes detected as differentially regulated at TE level. Number and fraction of meiotic (Supplementary Data 3) and translation (GO:0006412) genes are indicated on the right side.

Although a change in TE is informative because it points to regulation at the level of translation, a TE analysis also has its limitations. First, a change in TE alone does not indicate whether it is driven by changes in RNA level, RPF level or both. Second, inter-replicate variability in both RNA and RPF counts affects the statistical testing of TE changes, and relevant changes between stages might remain undetected due to this enhanced noise. Therefore, we also used DESeq2 to analyze the RNA and RPF data separately **(Supplementary data 1)**.

Over the time course covered by our experiments (PRE to PostD) 3700 genes varied significantly in RNA and 10194 genes in RPF amount (p < 0.005). A comparison of both datasets revealed 218 genes changing only at RNA level (RNA-only), 6712 genes changing only at RFF level (RPF-only) and 3482 genes showing a significant change in both, RNA and RPF (RNA-RPF) **(Figure 3A)**. For the 218 RNA-only genes, a translational mechanism can be envisioned that compensates for the change in RNA, keeping protein production stable. The 6712 RPF-only genes on the other hand are the best candidates for a translational regulation by which a uniform amount of RNA is translated to different degrees at different developmental stages. However, since our PCA as well as a Pearson’s correlation analysis indicated a slightly higher inter-replicate variability between the RNA samples compared to the RPF samples **(Supplementary figure 3C, Figure 3B)**, we wondered if this could contribute to the large number of RPF-only genes. Possibly, RNA levels of some genes are so variable between replicates, that statistical significance is not achieved in the RNA analysis, despite changing levels between stages. Indeed, when we compared inter-replicate variability between samples by calculating the coefficient of determination (*r^2^*) for counts, we observed a significant difference between RNA and RPF for the RPF-only group and the stable group, while this was not the case for the RNA-RPF group, thus inter-replicate variation might mask some RNA dynamics **(Figure 3C).** In addition, although generally high, the slightly lower *r^2^* value for the RNA data compared to RPF data suggests that, at least for some genes, the inter-replicate variability on RNA level is compensated on the translational level, possibly resulting in a more stable amount of protein. A heatmap of z-score normalized data of the RPF-only group visually supports the higher inter-replicate variability on RNA compared to RPF level **(Figure 3D)**.

**Figure 3.**
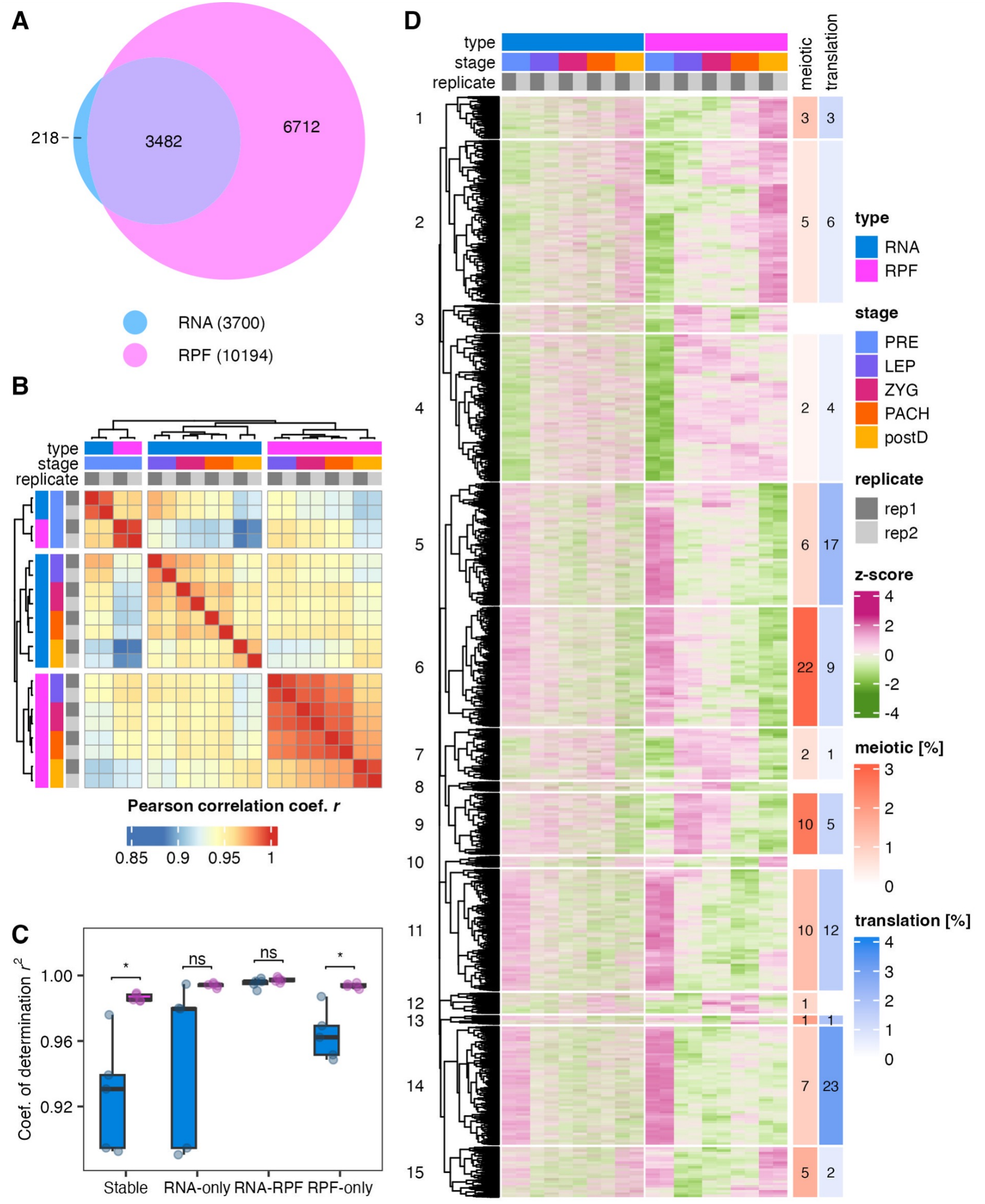
Distinct patterns of transcriptional and translational dynamics. **A** – Scaled Venn diagram comparing differentially expressed genes on RNA and RPF levels. **B** -Heatmap of Pearson correlation coefficients (*r)* between pairs of RNA and RPF samples (for sample legend see D (type, stage, replicate)). **C** -Coefficient of determination (*r^2^*) between replicates in different regulation groups (for sample legend see D (type)). **D** -VST and z-score normalised expression values for genes in the RPF-only set. Number and fraction of meiotic (Supplementary Data 3) and translation (GO:0006412) genes are indicated on the right.

While the expression patterns in the RNA-only and RPF-only groups are consistent with translational regulation, this is less straightforward in the case of genes that show a significant fluctuation at RNA as well as RPF level (RNA-RPF group). This group likely includes genes where the observed change in RNA and RPF is purely RNA-driven as well as genes where regulation on both levels might contribute. A Pearson’s correlation coefficient analysis showed that for 2238 genes (64%) in this group the RNA and RPF patterns are highly correlated (*r* > 0.75) and the level of correlation is largely independent of the expression strength **(Figure 4A, B)**. When we compared the stages in which RNA and RPF reach their maximum, we found that for 2194 genes (63%) RNA and RPF peak in the same stage while for 1288 genes (37%), the RPF peak is shifted by one or more stages with respect to the RNA peak **(Figure 4C)**. The group of genes for which RNA and RPF peak together likely includes genes regulated only at the RNA level, with RPF values mirroring RNA, as well as genes in which translational regulation enhances an RNA trend. Indeed, 379 of these 2194 genes (17%) also showed a significant change in TE with a peak in the same stage **(yellow bar, Figure 4C)**, indicating that translational control can be a means to amplify a given RNA pattern. Among the genes with different maxima, 316 (9%) showed the RPF maximum one stage later than the RNA maximum. Surprisingly, even more genes, 471 (14%), showed their RPF maximum one stage earlier, suggesting that a temporal adjustment of gene expression by translational regulation can occur in both directions. For the remaining 501 genes (14%) of the RNA-RPF group, the RPF behaviour seems even more uncoupled from the RNA pattern **(Figure 4C)**. Together, these results suggest that translational regulation not only allows for peak enhancement and temporal adjustment, but also for RPF patterns seemingly independent of the RNA pattern during the time course of meiosis **(Figure 4C, D)**

**Figure 4.**
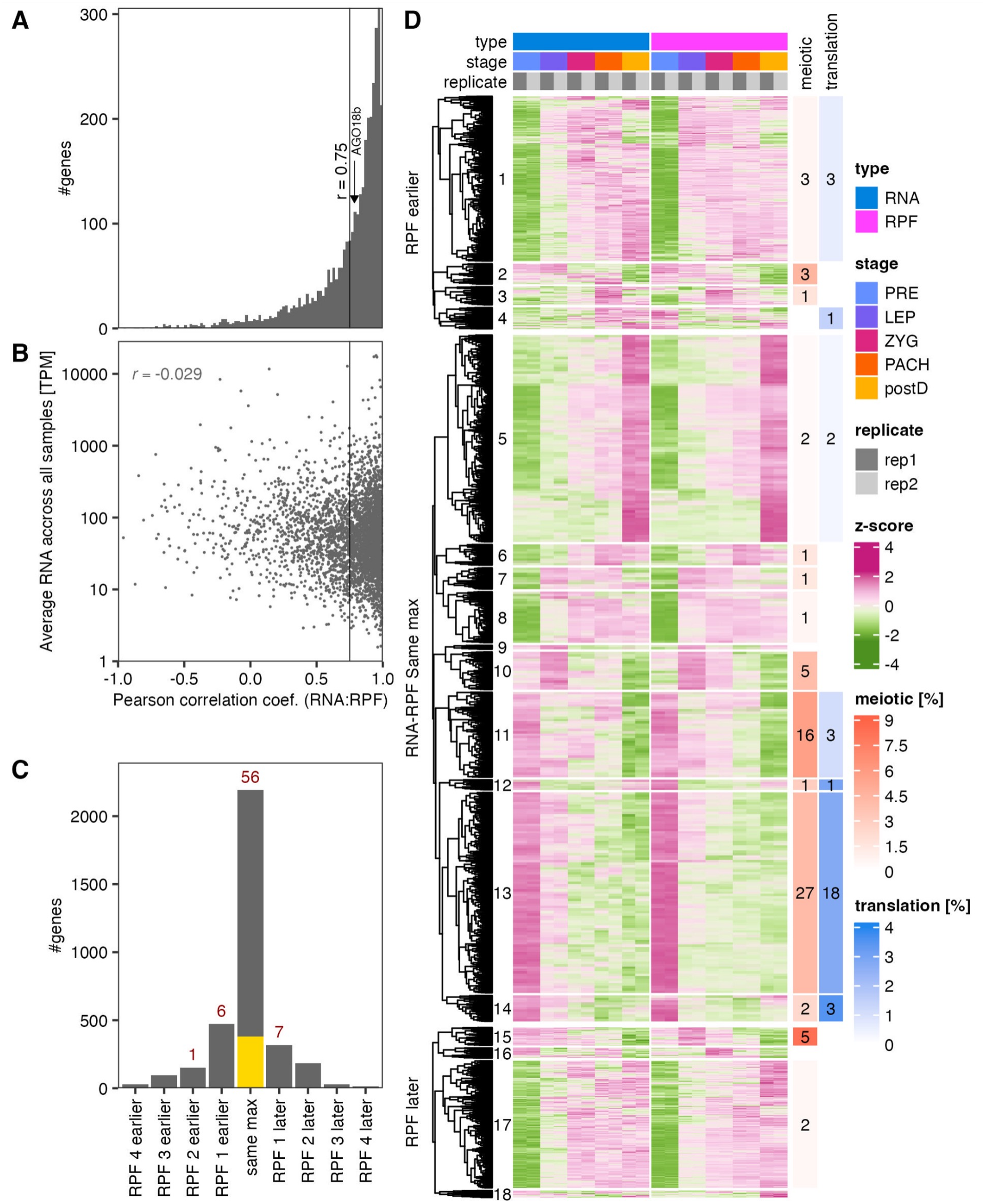
Transcriptional and translational dynamics in the RNA-RPF group. **A** – Histogram of the Pearson correlation coefficients (*r*) between RNA and RPF for every gene in the RNA-RPF group. **B** -Per Gene values from A compared to the average RNA level, normalised as TPM. **C** -Stage of the RPF-maximum compared to the stage of the RNA-maximum for all genes in the RNA-RPF group; yellow bar indicates same max-genes that overlap with the TE group and for which the TE also peaks in this stage; numbers indicate meiotic genes. **D** -VST and z-score normalised expression values for genes in the RNA-RPF set. Number and fraction of meiotic (Supplementary Data 3) and translation (GO:0006412) genes on the right.

A GO-term enrichment analysis **(Figure 2A)** shows no significantly overrepresented biological processes in the RNA-only group, and only two terms (*fatty acid metabolic process* and *intracellular protein transport*) are overrepresented in the group of RNA-RPF genes with an RPF peak shifted relative to the RNA peak. This suggests a heterogeneous composition of these groups, although it has to be taken into account that a smaller group size, such as the 218 genes in the RNA-only group, reduces statistical power. In contrast, genes of the RNA-RPF group for which RNA and RPF peak in the same stage are enriched for GO-terms that relate to the meiotic cell cycle (e.g., *microtubule-based movement*, *DNA replication* and *repair*, several terms related to DNA compaction), for terms likely reflecting the surrounding somatic cells (e.g., *photosynthesis*) and for terms potentially linked to communication between meiocytes and surrounding cells (e.g., *regulatory ncRNA-mediated gene silencing*). In addition, GO-terms related to lipid, carbohydrate and protein metabolism are overrepresented in this group. A link to protein metabolism is also present and even more pronounced in the RPF-only group, in which the GO-term *translation* is most significantly enriched (adjusted p-value 7.97x10^-18^), along with additional terms relating to protein production and turnover (e.g., r*egulation of DNA-templated transcription, mRNA processing/splicing, rRNA processing, ribosome biogenesis, protein folding, protein glycosylation, protein transport,* and *proteolysis*). Moreover, the RPF-only group shows enrichment for the terms *DNA repair*, *vesicle-mediated transport* and *cell division*, consistent with ongoing meiosis.

To define regulatory trends over the five developmental stages analyzed, we performed a clustering analysis of z-score-normalized expression values **(Figure 3D and 4D)**. Although this revealed diverse patterns, the most prominent changes appeared to occur from pre-leptotene to leptotene. To quantify this impression, we performed pairwise DESeq2 comparisons between consecutive stages (p < 0.01, Bonferroni adjusted, log2fold change > ± 1) and counted the number of significantly up- and down-regulated genes on RNA and RPF level. Indeed, particularly on RPF level, the largest number of genes changed significantly from PRE to LEP, including 1947 up- and 1615 down-regulated genes, suggesting that changes in translation contribute substantially to the transition into prophase **(Figure 5A)**. Following up on the enrichment of the GO-term *translation* in the RNA-RPF and especially in the RPF-only group, we performed a z-score clustering analysis for the well-defined group of cytoplasmic ribosomal proteins (Scarpin *et al*., 2023) **(Figure 5B)**. The widespread expression change between PRE and LEP is clearly reflected in these ribosomal protein genes with almost all showing decreased expression in leptotene, most pronounced at the RPF level. While the highest z-score for most ribosomal protein genes is found in the PRE sample, the later stages display different dynamics, for example a second, smaller rise in pachytene.

**Figure 5.**
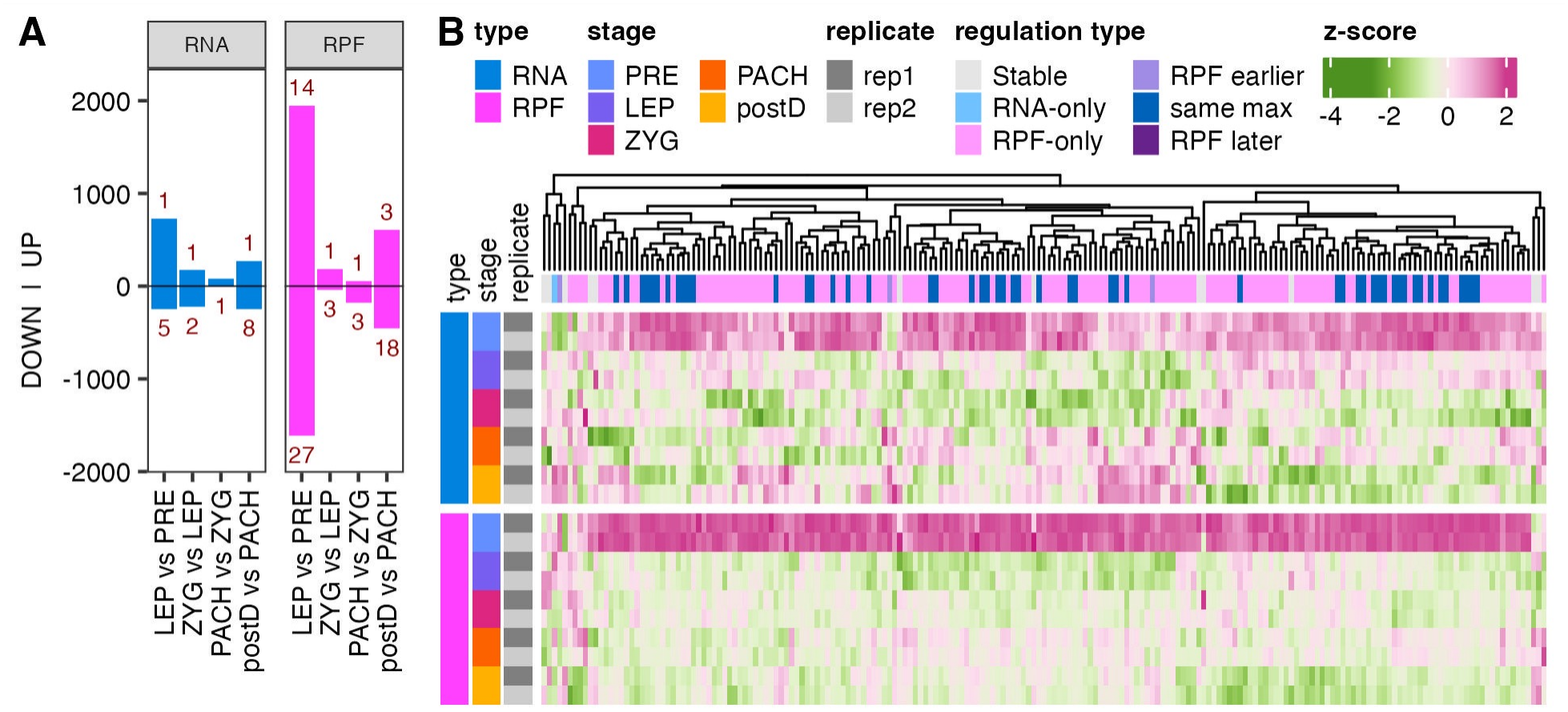
Prominent expression changes from pre-leptotene to leptotene. **A** – Pairwise comparison of meiotic time course samples for differentially expressed genes using a Wald test. Numbers of meiotic genes detected in every comparison are indicated above/below bars. **B** -VST and z-score normalised expression values for the ribosomal proteins genes.

### Translated uORFs in 5’UTRs of anther expressed genes

In addition to providing information on the translation of genes, RPF data with clear three-nucleotide periodicity also allow the identification of peaks of ribosome accumulation and uORF detection. Because RNase A, which was used in our experiments, preferentially cuts after pyrimidine residues, the 5′ or 3’ end of an RPF read did not always indicate the exact position of the ribosome. Despite this slight blurring, riboWaltz (Lauria *et al*., 2018) showed sufficient three-nucleotide periodicity for read lengths of 27, 30, and 33 nt, which were then used for uORF detection **(Supplementary figure 4)**. P-site offsets of 12 nt for 27 nt reads and 15 nt for 30 and 33 nt reads were calculated and the P-site frequency per position was plotted for all five stages **(Figure 6A)**. Within the CDS, the deduced P-site is in frame with the main open reading frame for the major fraction of the reads, while all three frames are more equally covered in the 3’ and 5’ UTR regions, supporting the reliability of the data **(Figure 6B)**. To avoid misinterpreting background noise and closely located genes as uORFs we aimed at continuous RNA read coverage and therefore filtered for genes with at least 50 raw reads in at least two RNA samples (8319 genes). An analysis of this gene set using Orfik (Tjeldnes *et al*., 2021) and RiboTISH (Zhang *et al*., 2017) identified uORFs for a total of 1161 genes. For 258 of the software-detected genes, a translated uORF was visually confirmed in the Integrative Genomics Viewer (IGV) (Thorvaldsdóttir *et al*., 2013) according to more stringent criteria **(see Material and Methods, Supplementary data 2)**.

**Figure 6.**
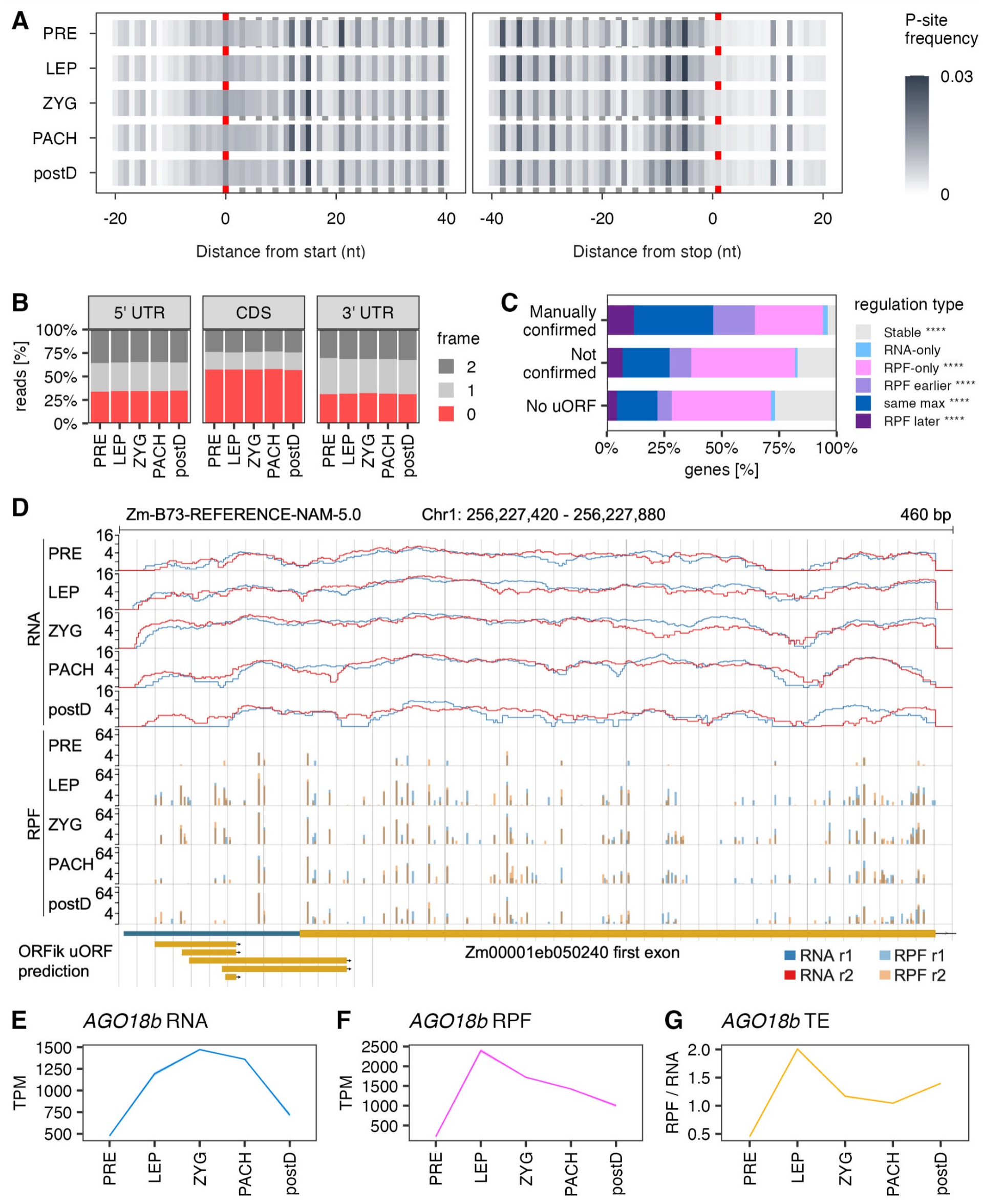
Translated uORFs in 5’UTR sequences. **A** – P-site frequency around start and stop codon, separated by stage. The biological replicates were averaged. **B** -P-site frequency in the three reading frames with respect to UTRs and CDS. **C** -Analysis of 8319 genes with at least 50 reads in at least two RNA samples for presence of translated uORFs in the 5’ UTR, grouped by automatic and manual detection of uORFs **D** -JBrowse 2 view of the first exon of *AGO18b* (*Zm00001eb050240*); predicted uORFs (all with non-canonical start-codons) are indicated; the read coverage is RPM normalised; for RPF the P-site frequency of 27, 30 and 33 nt long reads is shown **E, F, G** -*AGO18b* RNA, RPF and TE, respectively.

Among the translated uORF-containing genes, we found a higher percentage of genes of the RNA-RPF group compared to the genes without uORFs **(Figure 6C)**. While all three subtypes of the RNA-RPF group (RPF earlier, same max, RPF later) were underrepresented in no-uORF set, they were significantly overrepresented in the manually confirmed set (RPF earlier: 6% vs 18%, p = 7.7 x 10^-29^; same max: 18% vs 34%, p = 1.6 x 10^-20^; RPF later: 4% vs 12%, p = 1.4 x 10^-17^). Inspecting the uORF group more closely, we again noticed an AGO-gene with a prominent behavior, namely *AGO18b*. Here, several uORFs with a non-canonical start-codon were predicted by ORFik, with ribosomal footprints mainly detected in leptotene and zygotene **(Figure 6D).** *AGO18b* belongs to the RNA-RPF group with an RNA peak in zygotene and the RPF peak in leptotene, i.e. one stage before the RNA peak (cluster 1). In addition, it is among the top three genes with the most extreme change in TE, belonging to TE cluster 2 with low TE in the PRE sample and highest TE in the LEP sample **(Figure 6E-G)**. Thus, *AGO18b* shows a pattern consistent with regulation on translational level that accentuates an already significant transcriptional trend and maximal translation of the predicted uORFs coincides with stages of highest RPF amounts.

### Analysis of meiotic genes

To zoom in on the regulation of meiotic genes, we assembled a list of 247 candidate genes **(Supplementary data 3)**. This list includes genes with a demonstrated meiotic role in maize and genes whose putative orthologs have a known meiotic function in other organisms, mainly Arabidopsis. For 29 genes, reads were detected neither in the RNA nor the RPF data. Inspecting this non-detected group more closely, we found mostly members of gene families with multiple paralogs for which at least one of the other members was detected in our data, likely representing the family member(s) active during male meiosis. For example, Zm00001eb195020 (DFO), Zm00001eb216450 (HOP2/AHP2), Zm00001eb332550 (CYCB3;1) and Zm00001eb035350 (CDKB2;2) are the best candidates of their family for a male meiotic function **(Supplementary data 3)**. The non-detected genes were therefore excluded from further analyses. Of the remaining 218 genes (hereafter “meiotic genes*”*), 29 (13.3%) did not pass the expression filter of the DESeq2 analyses **(Figure 7A),** while 54 (24.8%) showed a significant change in TE **(Supplementary data 3)**. In the analysis where RNA and RPF were treated separately, 3 meiotic genes (1.4%) were found in the RNA-only, 74 (33.9%) in the RPF-only and 70 meiotic genes (32.1%) in the RNA-RPF group, while for the remaining 42 genes (19.3%), no significant change was detected at either the RNA or the RPF level **(Supplementary data 3).**

**Figure 7.**
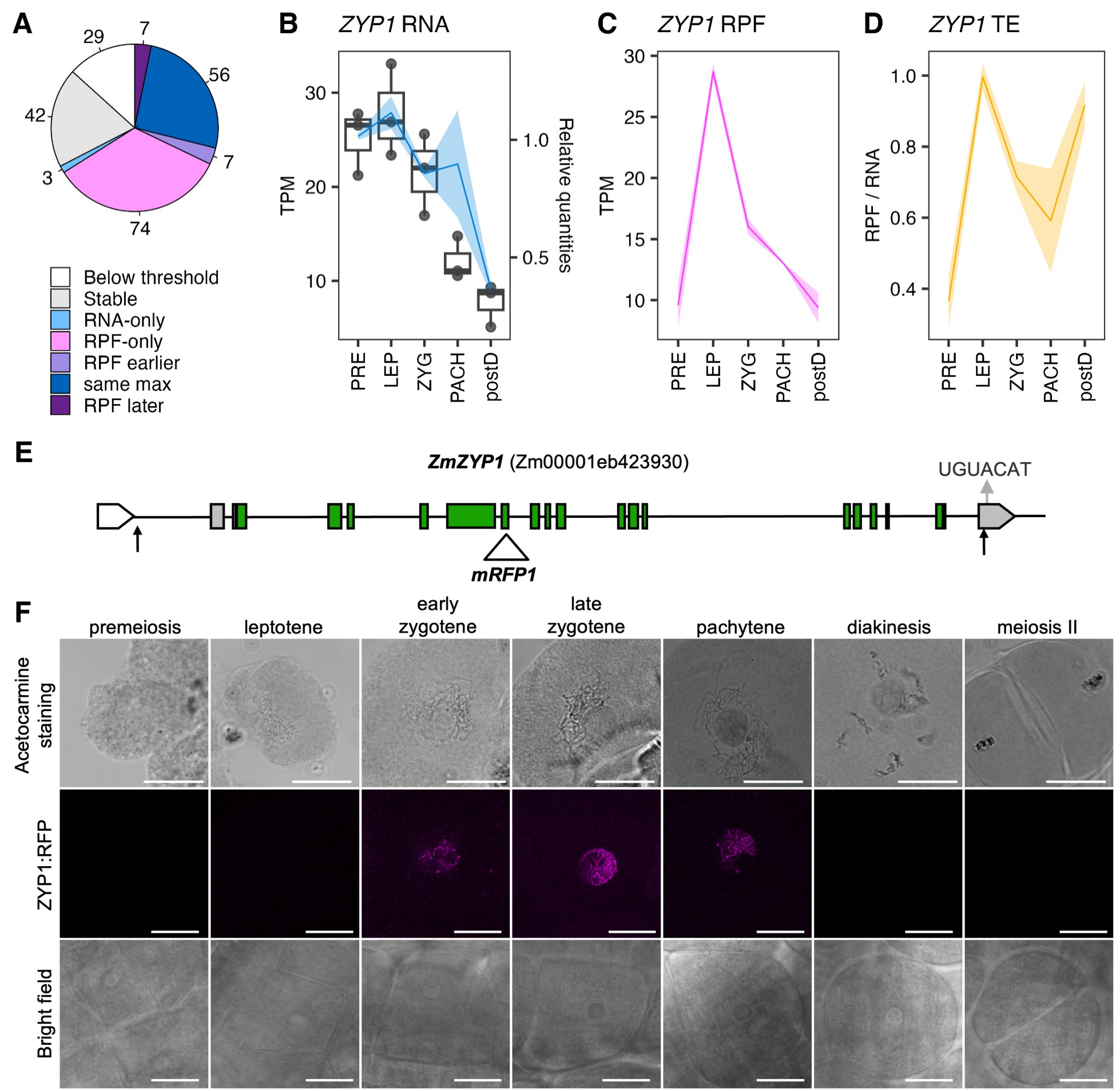
Translational regulation of *ZYP1* expression. **A** -Meiotic genes by regulation type, 218 genes total *(Below threshold* indicates genes that do not pass threshold of at least 10 reads in at least 2 RNA samples). **B** – RNA abundance of *ZYP1* in the sequencing dataset (blue, left scale) and measured by qPCR (grey, right scale). **C** – *ZYP1* RPF level in the sequencing dataset. **D** -Efficiency of *ZYP1* translation. **E** -Schematic representation of the genomic *ZmZYP1:RFP* reporter, arrows indicate the borders of the 13,2 kb genomic fragment used, part of a neighbouring gene is indicated in white. **F** – ZYP1:RFP localization over the course of meiosis, analysed by acetocarmine staining and confocal microscopy. Scale bar acetocarmine staining images 25 µm; confocal images 20 µm.

Meiotic genes were distributed across a range of TE profile clusters without an obvious global pattern **(Figure 2B)**. However, within the RPF-only and especially the RNA-RPF group, we observed a higher percentage of meiotic genes in clusters with strongest expression already in the PRE sample declining over the course of meiosis, than in clusters with low RNA/RPF values before leptotene and a rising trend. In addition, meiotic genes were present at an elevated percentage in clusters with an RPF peak in leptotene, namely RPF-only cluster 9 and RNA-RPF cluster 10 and 15 **(Figure 3D, 4D).**

### *ZYP1* transcription precedes translation

Among the genes that showed a steep rise in RPF levels between the PRE and the LEP sample, while RNA levels were already elevated in the PRE sample, we found three components of the SC, namely *ZYP1 (Zm00001eb423930) (Golubovskaya et al., 2011)*, and the orthologs of Arabidopsis *SCEP1 (Zm00001eb028220)* and *SCEP2 (Zm00001eb280040)* (Vrielynck *et al*., 2023) **(Supplementary data 3, Figure 3D (RPF-only cluster 9), Figure 7B-D)**. Our RPF data are consistent with the emergence of the ZYP1 protein in late leptotene/early zygotene, as supported by immuno-localisation experiments in *Arabidopsis*, rice and maize (Higgins *et al*., 2005; Wang *et al*., 2010; Golubovskaya *et al*., 2011). To test whether *ZYP1* RNA is abundant already prior to leptotene, as indicated by our RNA-seq data, we performed qRT-PCR using three biological replicates. In these experiments, *ZYP1* RNA was also detected at almost maximal levels in PRE samples, rising only slightly in leptotene and declining thereafter **(Figure 7B)**. In *C. elegans*, SC proteins are regulated post-transcriptionally by the Pumilio-family RNA-binding proteins FBF-1 and FBF-2, which bind the 3′ UTRs of the respective mRNAs. Deletion of the FBF binding motifs leads to precocious expression of SC proteins and a failure in proper SC formation (Merritt and Seydoux, 2010). Pumilio homology domain (PUM-HD)-containing proteins with different binding specificities are also present in plants and have been assigned functions in development and stress responses, but their mechanisms of action remain largely unexplored (Francischini and Quaggio, 2009; Huh, 2021). The maize PUM-HD gene family contains 19 members (Feng *et al*., 2023) and a potential PUM-binding motif matching the PUM consensus UGUAYAK (Ray *et al*., 2013) is present in the 3’UTR of *ZYP1,* 564 bp after the stop-codon. To test the relevance of this motif for maize *ZYP1* repression, we generated a genomic reporter construct that spans a region from 2.2 kb upstream of the start-codon to 0.5 kb downstream of the stop-codon, terminating 65 bp before the PUM motif. The construct also carries an RFP-tag (mRFP1), inserted directly after the codon for amino acid 460, to allow visualisation of the ZYP1 protein **(Figure 7E)**. When we analyzed this *ZYP1-RFP* reporter by confocal imaging in maize male meiocytes, no fluorescence could be detected in PRE and LEP samples. However, in zygotene short linear stretches of fluorescent signal were seen that gradually progressed into a pattern consistent with fully synapsed chromosomes during pachytene, after which the signal disappeared **(Figure 7F)**. Thus, our data indicate that deleting the major part of the 3’UTR including the potential PUM-binding motif allows for protein production in prophase I but does not lead to precocious accumulation of ZYP1 protein in maize.

## Discussion

Here, we analyzed the transcriptome and translatome of maize anthers at five developmental stages with an enhanced temporal resolution of meiotic prophase I. Our data reveal that both RNA and RPF levels in anthers are highly dynamic. The most profound changes were detected at the transition from pre-meiotic interphase to prophase I, not only with respect to RNA amount, as previously reported (Nelms and Walbot, 2019), but also at RPF level. Similarly, data from yeast display a large shift in expression between vegetative cells and cells entering meiosis and show that the final protein amount in meiocytes is regulated at multiple levels, namely at transcriptional, translational as well as protein stability level (Brar *et al*., 2012; Cheng *et al*., 2018; Eisenberg *et al*., 2018).

We observed different patterns in our data that are consistent with various types of translational regulation. One reason for translational control can be the need to compensate for more fluctuating RNA levels, a phenomenon previously described as translational buffering (Kusnadi *et al*., 2022; Rao *et al*., 2026; Blevins *et al*., 2019; Gerashchenko *et al*., 2012; Atlasi *et al*., 2020). The higher inter-replicate variation at the RNA level compared to the RPF level detected for the RPF-only group is consistent with the possibility that, for some genes, translation buffers RNA variability in meiotic anthers, although technical differences between RNA and RPF library preparation cannot be excluded. In addition, the relatively small group of genes with a significant change only at the RNA level contains promising candidates for translational buffering, as their RPF levels appeared stable between stages despite significantly changing transcript levels.

Furthermore, we observed cases in which translation seems to enhance a given RNA pattern, with RNA, RPF and TE peaking in the same stage. This behaviour, termed intensification or potentiation, has been reported in stress responses (Chothani *et al*., 2019; Preiss *et al*., 2003; Gerashchenko *et al*., 2012) as well as in developmental contexts, for example during the meiotic time course of fission yeast (Duncan and Mata, 2014).

Finally, we found instances in which RNA and RPF patterns were out of synchrony. Examples include genes for which both RNA and RPF deviate significantly from bulk behavior but peak at different stages, as well as the genes of the RPF-only group whose RNA levels did not change significantly during the meiotic period despite low inter-replicate variability. Data from yeast show that transcript toggling, i.e., the controlled change between a highly translated, but weakly transcribed and a highly transcribed, but poorly translated transcript variant, could be a reason for RNA and RPF peaking at different time points. It was suggested that uORFs in the longer, highly expressed transcripts dampen the expression of the respective main ORFs (Cheng *et al*., 2018). As we are working with a mixed population of cells, where differences in RNA and RPF peaks could be due to different translational efficiencies in different cell populations, we cannot deduce at this point if transcript toggling plays a role in maize anther development. However, the gene groups with non-correlated RNA-RPF behaviour harbour good candidates to investigate whether such regulation also occurs in plants.

A possible case of uORFs positively influencing gene expression is *AGO18b.* For this gene we observed the most prominent uORF translation coinciding with stages of high RPF signal for the main ORF, namely in leptotene and zygotene. While previously uORFs have been described mainly as negative regulators of translation (Mueller and Hinnebusch, 1986; Juntawong *et al*., 2014; Johnstone *et al*., 2016; Lei *et al*., 2015; Wang and Wessler, 1998; Wang *et al*., 2025; Wang *et al*., 2026), a recent comprehensive analysis of human RPF profiles detected more than 90% of differentially translated uORFs and their associated main ORFs to change in the same direction (Chothani *et al*., 2022). In addition, during yeast meiosis, a positive correlation has been detected between uORFs with non-canonical start-codons and expression of the main ORF (Brar *et al*., 2012). Notably, for most of the genes with asynchronous RNA and RPF peaks, we see a shift by one stage, suggesting that translational regulation may be a kind of temporal adjustment of the global RNA trend. More in-depth analyses are necessary to deduce whether uORFs with non-canonical start-codons, as detected for *AGO18b,* are a possible means to precociously boost translation leading to a pattern in which an RPF peak slightly precedes the RNA peak.

In our enrichment analyses, the GO term *translation* stood out with respect to gene number and significance, most prominently in the RPF-only class. In line with this, it has been suggested that the translational machinery itself may be a prominent target of translational regulation under hypoxia-induced stress in Arabidopsis (Juntawong *et al*., 2014). Focusing on genes encoding cytoplasmic ribosomal proteins, we found that most showed a high RPF level in the PRE sample and dropped thereafter, a pattern that was partly also seen at the RNA level, consistent with an earlier study (Nelms and Walbot, 2019). Although it is unclear which cells of the anthers are affected by this mainly translation-controlled change in translational machinery, data from yeast suggest that meiocytes are plausible candidates. In yeast, the transition into meiosis correlates with a drastic drop not only in the production but also in the abundance of a large cluster of ribosomal proteins. In addition, remaining ribosomal proteins seem to be turned over at the end of meiosis II, suggesting that yeast spores start with a fresh set of ribosomes (Eisenberg *et al*., 2018). Consistent with this, a recent analysis of translational efficiency during maize anther development showed a strong overrepresentation of the GO term *translation* in a gene cluster with a TE maximum in anthers containing trinucleate microspores, possibly reflecting a rebooting of the translational machinery in the gametophytic phase (Wang *et al*., 2026). Based on electron microscopy, a turnover of the ribosome population has also been proposed for lily meiocytes, with a drastic decline in ribosome amount until diakinesis and restoration by tetrad stage, which has been interpreted as a preparatory step for the gametophytic phase (Dickinson and Heslop-Harrison, 1977; Mackenzie *et al*., 1967). In addition to supporting a general ribosomal turnover before the start of the haploid phase, our data also suggest some ribosome gene dynamics during prophase I. Further analyses are needed to determine whether and to what extent these dynamics reflect a regulatory function during meiosis itself. Finally, as translational inhibition has been shown to be necessary for meiotic exit in Arabidopsis (Cairo *et al*., 2022; Cairo *et al*., 2026), it is tempting to speculate that a global reduction in ribosome amount contributes to this process.

Focusing on meiotic candidate genes, our data narrow down the family member(s) most likely active during meiosis, which can be tested by mutant analysis, making our data a valuable resource for future studies. About half of the meiotic candidate genes expressed in our dataset showed their highest RPF values already before the onset of prophase I. Although ribosome footprints do not necessarily mean active translation, no obvious indication of stalled ribosomes was observed. Our data therefore suggest that a large fraction of genes with a meiotic function are already strongly translated before leptotene. At the same time, we also found meiotic genes with a significant rise in RPF and TE during prophase I, with *ZYP1* as a prominent example. Our data are consistent with translational repression of *ZYP1* before leptotene, reminiscent of findings in *C. elegans,* where precocious translation of SC proteins in germline cells and their precursors is inhibited by the binding of FBFs to the 3’UTR (Merritt and Seydoux, 2010). However, translational repression of maize *ZYP1* before leptotene seems independent of the major part of the 3’UTR, including a potential PUM-binding motif, pointing to a different mode of regulation that remains to be identified.

Overall, the diversity of RNA, RPF and TE profiles observed in anthers over the time course of meiosis suggests a plethora of regulatory inputs especially on translational level and sets the stage to decipher the regulatory mechanisms involved.

## Material & Methods

### Plant materials and growth conditions

Maize (*Zea mays*) plants of the inbred line A188 were used in this study. Seeds were sown directly on soil and plants were grown in a greenhouse (16h light around 24°C/ 8h dark around 22°C).

### Maize meiocyte staging

The meiotic stage of maize anthers was determined by acetocarmine staining (Sheehan and Pawlowski 2012). For the RPF and RNA libraries, the developmental gradient was exploited as follows: anthers of two adjacent spikelets (positions 2 and 3 of four consecutive spikelets) were collected for library preparation (see below), and their meiotic stage was inferred by acetocarmine staining of the two directly flanking spikelets (positions 1 and 4). For staining, spikelets were fixed in 3:1 (v/v) ethanol:acetic acid for a minimum of 24 h at 4 °C, washed with 70% ethanol and stored at 4 °C. Fixed spikelets were dissected, and the anthers of the upper floret were isolated and transferred to a drop of acetocarmine solution (2% acetocarmine, 45% acetic acid) on a microscope slide. Anthers were squashed in the acetocarmine solution and covered with a cover slip. After heating the slide for 10 min at 60°C, the meiotic stage was determined using a Zeiss Axioskop light microscope.

For qRT-PCR analysis, spikelets were dissected, and two anthers from the upper floret were flash frozen and used for RNA isolation. Their stage was inferred from the third anther of the same floret, which was isolated, transferred to acetocarmine solution and staged as described above.

### Total RNA and polysome isolation

First, anthers of the upper floret of a spikelet were isolated and flash frozen using liquid nitrogen. After stage determination, 100-150 anthers were pooled per meiotic stage, and ground into fine powder. Total RNA and polysomes were isolated as published with some modifications (Lukoszek *et al*., 2016; Mustroph *et al*., 2009). Total RNA was extracted using TRIzol reagent (Invitrogen), choloroform-IAA (0.1 Vol, 24:1) was added, incubated (3 min, RT) and centrifuged (15 min, 4°C, 14.000 xg). Supernatant was isolated and RNA was precipitated by adding isopropanol (1 Vol, 100%) for 3h at -20°C. After centrifugation (40 min, 4°C, 21.000 xg), the pellet was dissolved in ice-cold ethanol (80%, RNase free), centrifuged (20 min, 4°C, 21.000 xg) and dissolved in DEPC-water). DNase treatment was performed (Fermentas), RNA was purified using clean & concentrator-5 spin columns (ZYMO Research, CAT R1016), RNA integrity was checked using Aligent Bioanalyzer 2100 (RNA 6000 Nano Kit, Agilent, CAT 5067-1511) and spiked with ERCC RNA Spike-In Mix (Ambion, CAT 4456740). rRNA was depleted using RiboMinus Plant Kit (Invitrogen, CAT A10838) and the total RNA was randomly fragmented by alkaline lysis in alkaline fragmentation solution (2 mM EDTA, 12 mM Na2CO3, 87 mM NaHCO3) for 40 min at 95°C. The randomly fragmented RNA was recovered by precipitation.

For the isolation of polysomes, the ground anthers were mixed in polysome extraction buffer (0.2 M Tris pH 7.5, 0.2 M KCl, 0.025 M EGTA, 0.035 M MgCl2, 1% Brij-35, 1% Triton X-100, 1% Igepal CA 630, 1% Tween 20, 1% DOC, 1% PTE, 5 mM DTT, 1 mM AEBSF, 100 μg/ml cyclohexamid, 100 μg/ml chloramphenicol) and incubated on ice for 10 min. The supernatant, after 2 rounds of centrifugation (20 min, 4°C, 16.000 xg), was loaded onto a sucrose cushion solution (0.4 M Tris pH 7.5, 0.2 M KCl, 0.005 M EGTA, 0.035 M MgCl2, 1.75 M sucrose, 5 mM DTT, 100 μg/ml cyclohexamid, 100 μg/ml chloramphenicol) and ultracentrifuged (2.5 h, 4°C, 170.000 xg, Optima MAX-XP with TLA-55 fixed-angle rotor, Beckman Counter). The ribosome containing pellet was gently resuspended in ice-cold resuspension buffer (0.2 M Tris pH 7.5, 0.2 M KCl, 0.025 M EGTA, 0.0035 M MgCl2, 5 mM DTT, 100 μg/ml cyclohexamid, 100 μg/ml chloramphenicol).

### Digestion and isolation of RPFs

Purified polysomes (15 μg) were digested with RNase A (0.5 U) at 22°C for 45 min and directly loaded onto 15-60% sucrose gradient and ultracentrifuged (1h, 4°C, 237.000 xg, Optima XPM with SW 55 Ti swinging-bucket rotor, Beckman Coulter). The monosome fraction was extracted using the hot acid phenol method: SDS (0.1 Vol, 10%) was added and incubated at 65°C, where after preheated acid phenol-chloroform (1 Vol, 5:1, pH 4.5, Ambion) was added and incubated for 10 min at 65°C. After 10 min on ice and centrifugation (5 min RT, full speed), the aqueous phase was separated, acid phenol-chloroform (1 Vol) was added, vortexed (5 min, RT) and centrifuged (5 min, RT, full speed). The aqueous phase was separated, chloroform-IAA (1 Vol, 24:1) was added, vortexed (1 min, RT) and centrifuged (5 min, RT, full speed). The aqueous phase was separated, glycogen (2 μl) and NaOAc (0.1 Vol, 3 M, pH 5.5) added and the RPFs were concentrated by isopropanol and ethanol precipitation and dissolved in DEPC-water. rRNA was depleted using RiboMinus Plant Kit.

### Preparation of RPF and total mRNA libraries

The sequencing libraries were prepared according to Ingolia et al. (Ingolia *et al*., 2009). Purified RPFs and fragmented RNA were dephosphorylated (T4 PNK, New England Biolabs), loaded onto a 15% TAE-polyacrylamide gel (Acrylamid 40, acrylamide/polyacrylamide 19:1; 8M urea) and run for at least 1h at 9mA. After staining with SybrGold for 10 min in the dark, fragments of the size 25-35 nucleotides were cut out of the gel and isolated by centrifugation (5 min, RT, 17.000 xg) to crush the gel, eluted by incubating with stop/precipitation solution (3 M NaACo, pH 5.5, glycogen and RiboLock (Thermo Fisher Scientific)) for 4h at 4°C and purified by precipitation with isopropanol. To those fragments 3’ and 5’ adaptors were ligated (T4 RNA ligase, New England Biolabs) and reverse transcript into cDNA by using Rever Aid H Minus Reverse Transcriptase (Fermentas). RNA was degraded by adding NaOH (1 M) and incubated for 10 min at 90°C and neutralized (1 M HEPES-NaOH, pH 7.0). The libraries were amplified and barcoded, after an optimization round, with Pfu DNA polymerase (Fermentas) and purified by loading on a 10% TAE-polyacrylamide gel (Acrylamid 40, acrylamide/polyacrylamide 19:1), run for at least 1.5h at 12 mA, fragments of 140 bp cut out of the gel isolated by centrifugation (5 min, RT, 17.000 xg) to crush the gel in DNA elution buffer (10 mM Tris-HCl, pH 8.0, 300 mM NaCl and 1 mM EDTA), eluted by incubating with stop/precipitation solution (0.1 vol, 3 M NaACo, pH 5.5, glycogen) and purified by precipitation with isopropanol and resuspended in MilliQ-water. The library size and concentration were determined by using the Bioanalyzer 2100 (DNA 1000 Kit, Aligent, CAT 5067-1504) and Qubit (dsDNA HS kit, Life Technologies, CAT Q32851). The libraries were subjected to deep sequencing on the Illumina Hiseq 4000/2500 platform.

### RNA-seq and Ribo-seq data processing

Quality control of Illumina reads was performed using FastQC (RRID:SCR_014583). Sequencing adaptors were trimmed using the Trim_galore! (RRID:SCR_011847) with stringency 3 and other parameters at default. The trimmed reads were first aligned to maize non-coding RNA sequences according to the Zm-B73-REFERENCE-NAM-5.0.60 annotation using STAR (Dobin *et al*., 2013) end-to-end alignment allowing one mismatch. The reads that did not map to the non-coding RNA were then aligned to the Zm-B73-REFERENCE-NAM-5.0 maize genome sequence using STAR end-to-end alignment allowing two mismatches and up to ten multimappers. Data from Dukowic-Schulze (Dukowic-Schulze, Sundararajan, *et al*., 2014) were re-analyzed using the same pipeline. Distribution of reads according to genome position was analyzed using RiboWaltz (Lauria *et al*., 2018) (functions frame_psite, metaheatmap_psite, rends_heat), RiboMiner (Li *et al*., 2020) (functions StatisticReadsOnDNAsContam, LengthDistribution), and windowCoveragePlot from ORFik (Tjeldnes *et al*., 2021).

The count matrix was generated using HTSeq (Putri *et al*., 2022), using only unique mappers. Data from EnsemblPlants retrieved via BiomaRt (Durinck *et al*., 2009) were used to filter protein-coding genes and to calculate TPM normalization. The threshold of 5 TPM was used to compare transcribed genes between different datasets (Dukowic-Schulze, Sundararajan, *et al*., 2014). Principal component analysis and PCA loadings were calculated using the PCAtools R package (Kevin Blighe, Anna-Leigh Brown, Vincent Carey, Guido Hooiveld, Aaron Lun, 2019). The DESeq2 package (Love *et al*., 2014) was used to find differentially expressed genes on RNA, RPF and TE level as interaction term between RNA and RPF (∼ replicate + type + stage + stage:type). The genes with at least ten reads in at least two RNA replicates were used, and the likelihood-ratio test (LRT) with a p-value < 0.005 was performed. If a gene was detected as differentially expressed at both RNA and RPF level, the Pearson correlation coefficient r was calculated. A Simple Enrichment Analysis was used to check any overrepresentation in analyzed data versus the maize biological process GO-annotations, retrieved from the Ensembl Plants database using biomaRt. To determine overrepresented GO-terms, the enricher function from the clusterProfiler package (Yu *et al*., 2012) with the thresholds of set size between 5 and 500 genes, log2FoldChange > 1, and p-value < 0.01 with Benjamini-Hochberg adjustment was used. In order to visualize gene expression patterns for different regulation groups, the variance stabilizing transformation (VST) was performed with DESeq2 on raw reads, and its z-score was calculated. The obtained values were hierarchically clustered using the ComplexHeatmaps package (Gu *et al*., 2016). To compare meiotic stages pairwise, the Wald test from DESeq2 package was used.

Before the automatic uORF detection, the p-site offset was detected 12 nt for 27 nt long reads, and 15 nt for 30 nt and 33 nt long reads with RiboWaltz. The uORF detection was done using a reduced gene set with at least 50 reads in at least two RNA samples. On the one hand, RiboTISH (Zhang *et al*., 2017) with the aforementioned offsets was run for each RPF sample alignment file. The ORFs were selected only if detected in both replicates of a meiotic stage. The uORFs were then filtered by the “5′UTR” value of the TisType column of an output table. On the other hand, the find_uORFome function from the ORFik package (Tjeldnes *et al*., 2021) was used with default parameters.

Both automatic uORF annotations were manually validated in the IGV (Thorvaldsdóttir *et al*., 2013) program using the following criteria: i) main ORF and UTRs are covered with RNA reads; ii) putative uORF covers a region outside any coding exon of any splice variant; iii) uORF has at least three codons each with reads detected; iv) uORF is not only located 25-31 nt prior to the start-codon where an RNase A artefact is detected; v) putative uORF has more reads than surrounding UTR region.

### qRT-PCR analysis

First, anthers were isolated and flash frozen. After stage determination, 100 anthers were pooled per meiotic stage, and ground into fine powder. mRNA was isolated using the innuPREP Plant RNA Kit (Analytik Jena) with an additional step of DNase I (QIAGEN) digestion on column. cDNA was synthetised using RevertAid First Strand cDNA Synthesis Kit (Thermo Fisher). The qPCR was performed in three technical and three biological replicates using the LightCycler 480 II (Roche). Selenium-binding protein 3 (SeBP3; Zm00001eb143460), Zinc-finger of C2H2 type (CL16923; Zm00001eb246730) and Probable alpha-mannosidase (AMA1; Zm00001eb113240) were used as reference genes. Primers for *ZYP1* and reference gene amplification are listed in **Supplementary table 2**. qPCR results were analyzed and visualized in R.

### Reporter construction

To generate the *ZYP1* (A188) genomic reporter a 13.2 kb genomic fragment from 2.2 kb upstream of the start-codon to 500 bp downstream of the stop-codon has been subcloned into the entry vector *pENTR2B* by three-fragment seamless ligation cloning extract (SLiCE) cloning (Y., Zhang *et al*., 2014). The coding sequence of *mRFP1* (Wu *et al*., 2013) was inserted after the codon for amino acid 460 (internal tag), likewise by SLiCE. For sequences of the primers used to generate the respective SLiCE-fragments see **Supplementary table 2**. The final construct was then inserted in the destination vector *p7oM* by Gateway LR reaction (Thermo Fischer Scientific). *p7oM* was created by adding a Gateway cassette to p7oM-LH (DCS, https://dna-cloning.com/binaries/). The construct was introduced into Agrobacterium and transformed into maize according to Ono et al. (Ono *et al*., 2026)

### Confocal microscopy

For protein localization experiments, healthy florets were dissected and the male reproductive organs were isolated. Anthers of different stages (one per spikelet) were imaged using a ZEISS LSM900 confocal microscope with 40X/1.0 DIC objective (Carl Zeiss AG, Oberkochen, Germany). mRFP was excited at a wavelength of 561 nm, and detected 520-650 nm, respectively. Autofluorescence was detected between 680-750 nm.

### Disclosure of AI Use

During the finalization of this manuscript, the authors used Claude Sonnet 5 and 5.5 (Anthropic, accessed September -November 2026) to improve the clarity of selected phrases/paragraphs (language support). ChatGPT (free version, accessed June 2025 -October 2026) was used for coding support to generate figures. The authors reviewed, edited, and approved all text and code, and take full responsibility for the content.

## Data Statement

The data in this study have been deposited in the European Nucleotide Archive (ENA) at EMBL-EBI under accession number PRJEB131075 (https://www.ebi.ac.uk/ena/browser/view/PRJEB131075).

## Author Contributions

The experimental design was done by J.D.J.-B., Z.I., M.H. and A.S. Sample collection and libraries were prepared by J.D.J.-B., together with F.A. and R.R., and analyzed by A.O.S.. Additional experiments were conducted by J.D.J.-B. and A.O.S. and the genomic reporter was made by M.B.. Manuscript was written by J.D.J.-B., A.O.S., M.H. and A.S. with the final approval from all authors.

## Acknowledgements

We would like to thank Johannes Wagner (University of Hamburg), Dermot Harnett (MDC Berlin) and Jason Sims (CCRI Vienna) for their support with the preliminary data analysis; Olga Ermakova (EMBL Heidelberg) and Gilles Gasparoni (Universität des Saarlandes) for sequencing support; Gloria Brar (University of Berkeley) for her critical discussion and input; and funding from the DFG (SCHN736/8-1; SPP1935) and DAAD (Scholarship -Master Studies for All Academic Disciplines 2022/2024).

## Supporting Information

**Supplementary table 1.** Read numbers mapping to different genomic features.

**Supplementary table 2.** Primers used in this study

**Supplementary figure 1. Bioinformatics pipeline of this study. A** – Sequenced data preparation and alignment. **B** – Differential expression analysis. **C** – Quality control (QC). **D** – uORF detection.

**Supplementary figure 2. Read characteristics. A** – Genomic localization of aligned reads. **B** – Length distribution of aligned reads. **C** – Averaged normalized distribution of reads across transcripts.

**Supplementary figure 3. Sample comparison. A** – Pairwise comparison of raw read values between two replicates. **B** – Coefficient of determination between two replicates across RNA and RPF time points. **C** – PC3 differentiates between meiotic prophase (LEP, ZYP, PACH) and other samples (PRE, postD). **D** – The genes in the top/bottom 5% of PC1 and PC3 loadings.

**Supplementary figure 4. Mapping position of RPF read ends. A** – 5’- and 3’-ends of RPF reads in the PRE samples around the start- and stop-codon.

**Supplementary dataset 1.** Expression values and regulation type of all *Zea mays* protein coding genes

Supplementary dataset 2. uORF analysis

**Supplementary dataset 3.** Expression values and regulation type of *Zea mays* meiotic candidate genes

## Conflict of Interest Statement

Authors declare no conflict of interest.

## Supplementary Figures

**Supplementary figure 1.**
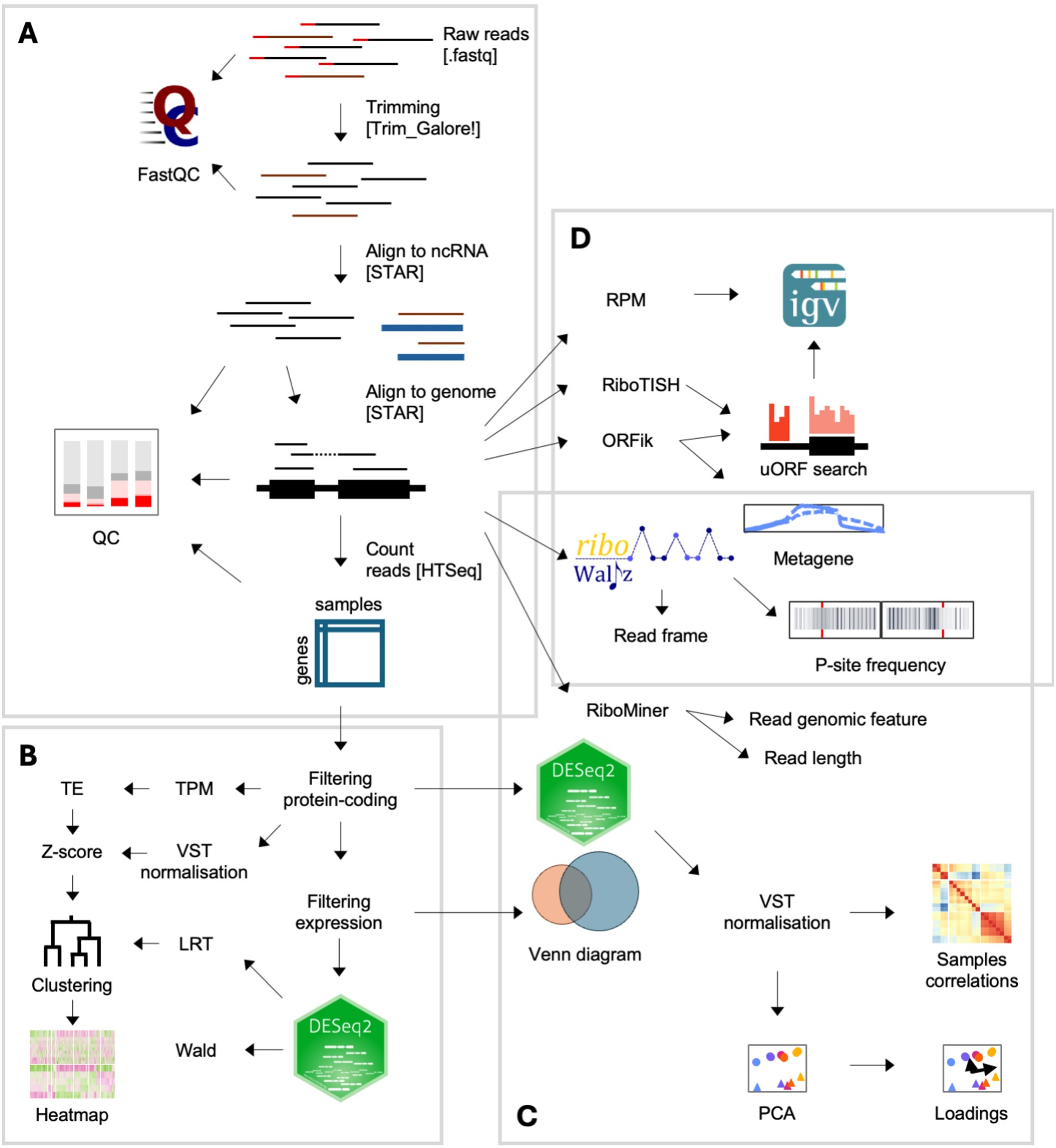
Bioinformatics pipeline of this study. A -Sequenced data preparation and alignment. B -Differential expression analysis. C -Quality control (QC). D -uORF detection.

**Supplementary figure 2.**
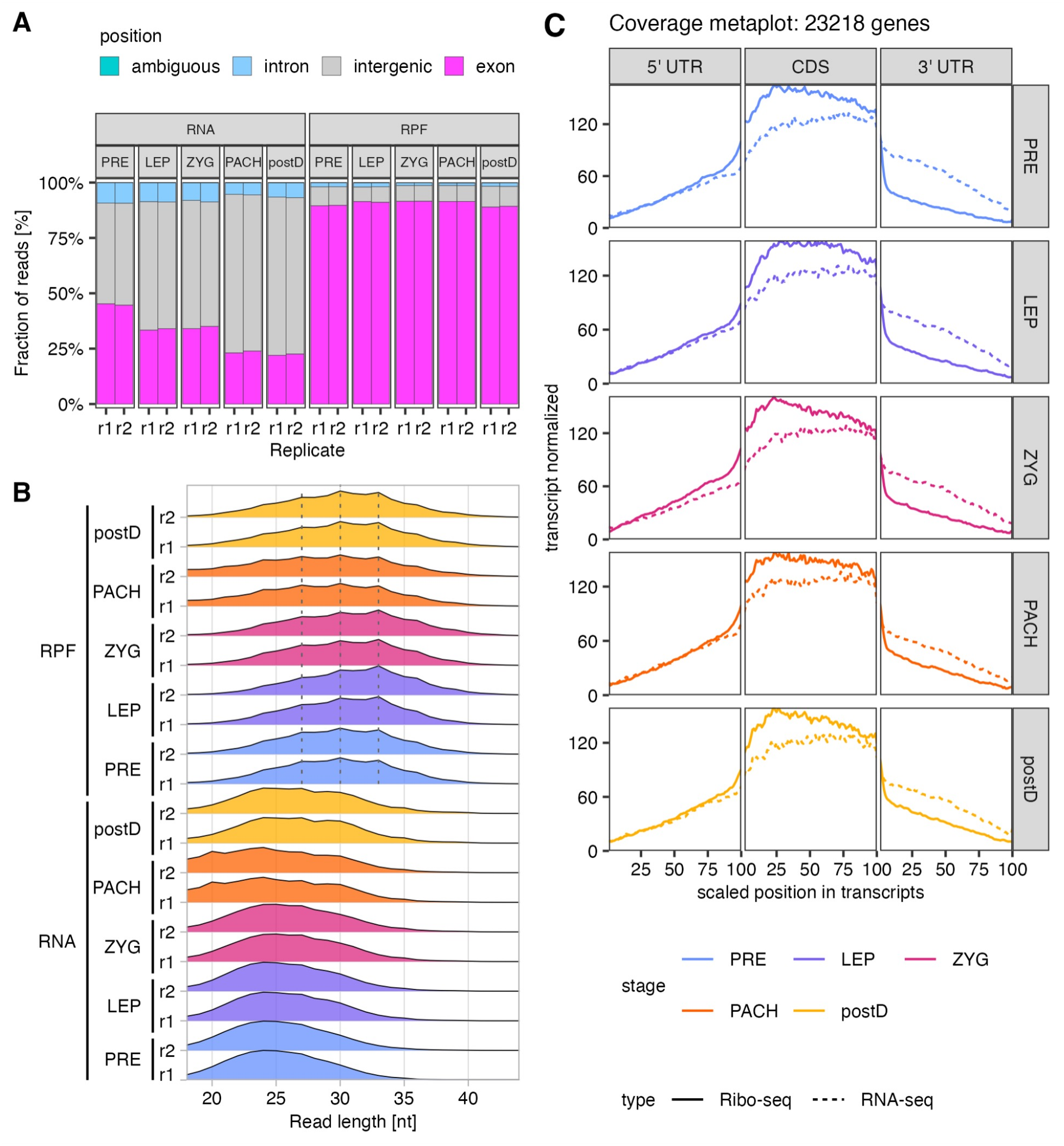
Read characteristics. A -Genomic localization of aligned reads. B -Length distribution of aligned reads. C -Averaged normalized distribution of reads across transcripts.

**Supplementary figure 3.**
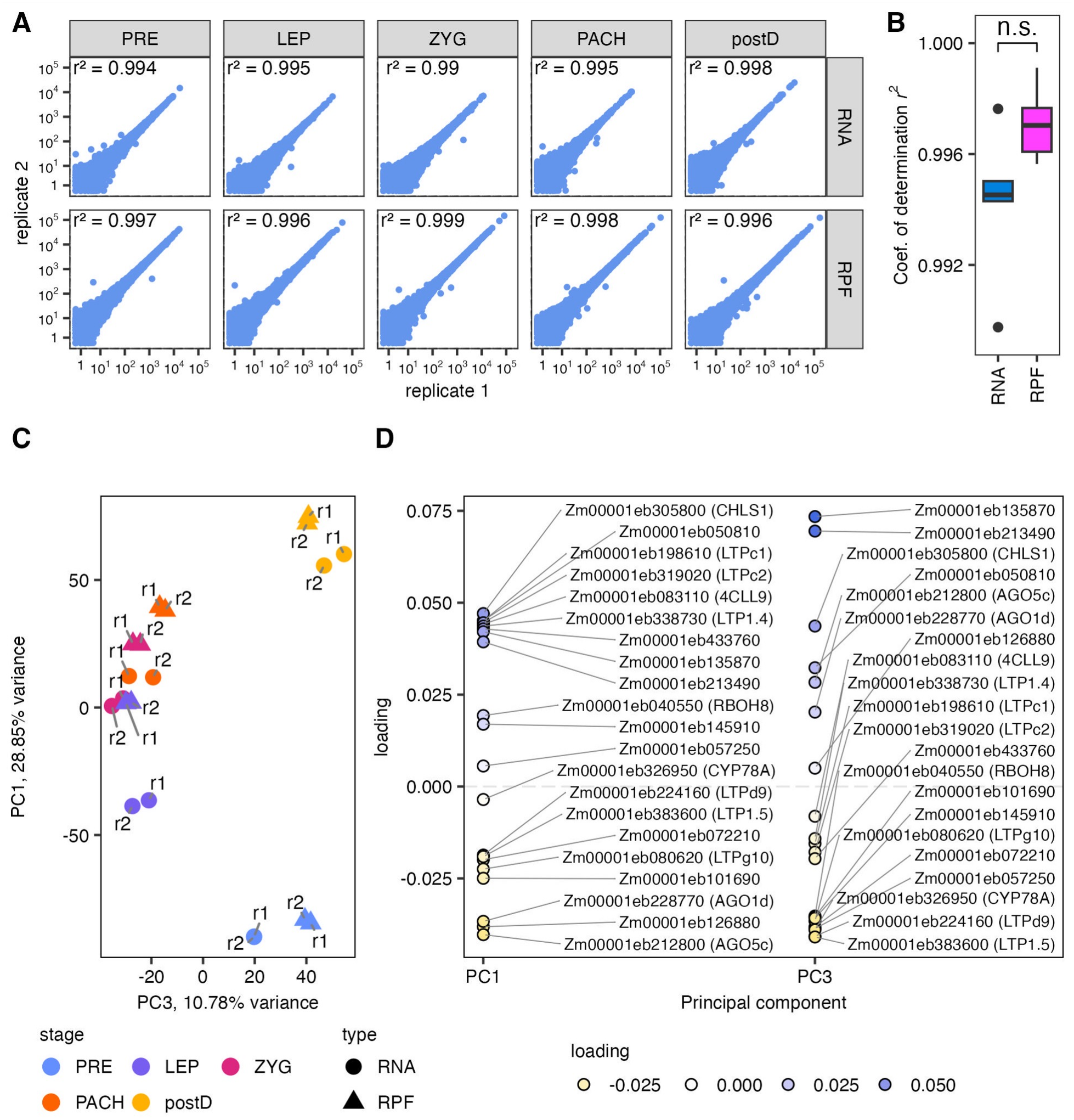
Sample comparison. A – Pairwise comparison of raw read values between two replicates. B – Coefficient of determination between two replicates across RNA and RPF time points. C – PC3 differentiates between meiotic prophase (LEP, ZYP, PACH) and other samples (PRE, postD). D – The genes in the top/bottom 5% of PC1 and PC3 loadings.

**Supplementary figure 4.**
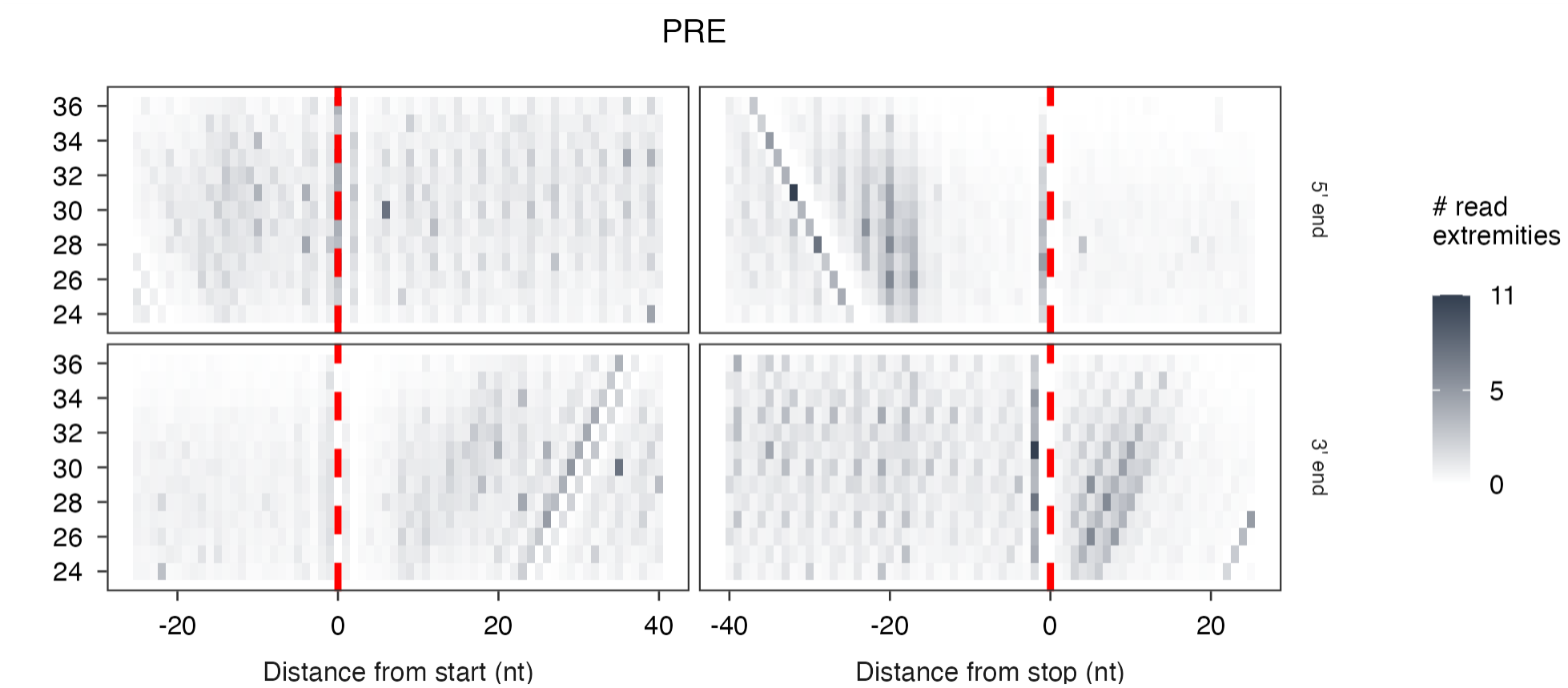
Mapping position of RPF read ends. A – 5’- and 3’-ends of RPF reads in the PRE samples around the start- and stop-codon.

## Notes

### Competing Interest Statement

The authors have declared no competing interest.

